# Evidence for biomechanical homeostasis in gametophores of the moss *Physcomitrium patens* under altered gravity

**DOI:** 10.64898/2026.12.08.772134

**Authors:** Hiroyuki Kamachi, Yusuke Onoda, Rina Shinhama, Ichirou Karahara, Yuko T. Hanba, Yuji Hiwatashi, Toru Shimazu, Tomomi Suzuki, Motoshi Kamada, Daisuke Tamaoki, Atsushi Kume, Tomomichi Fujita

## Abstract

Gravity influences plant form and mechanical performance, yet how bryophyte shoots adjust their biomechanics across different gravity levels remains poorly understood. We investigated morphological and mechanical responses to altered gravity in gametophores of the moss *Physcomitrium patens*. Gametophores were cultivated under microgravity and artificial 1 *g* aboard the International Space Station, with ground-based 1 *g* controls, and under 1 *g* and 10 *g* in separate hypergravity experiments. We assessed growth and stem morphology and evaluated stem mechanical properties using three-point bending tests. In both experiments, stems were shorter and thicker at higher gravity levels. The second moment of area increased, whereas the estimated effective elastic modulus decreased. No statistically significant differences in stem bending stiffness were detected among gravity treatments in either experiment. These opposing changes in stem geometry and estimated effective elastic modulus are consistent with the possibility of biomechanical homeostasis in moss gametophores.

## Introduction

Gravity is a constant environmental factor that influences plant growth, development, and mechanical support. Plants use gravity as a directional cue for growth and morphogenesis, as demonstrated by gravitropism (Li *et al*., 2021; Wang *et al*., 2026), circumnutation (Kobayashi *et al*., 2019; Wu *et al*., 2020), and the positioning of peg formation in cucumber seedlings (Takahashi *et al*., 2000; Yamazaki *et al*., 2016). In addition to guiding growth orientation, gravity imposes a mechanical load on terrestrial plants. As plants increase in size, their supporting organs must withstand greater gravitational forces. The relationship between plant height and stem diameter in many species reflects the importance of mechanical support during growth (Niklas, 1998).

Plants respond to changes in gravitational loading through morphological and mechanical adjustments, collectively referred to as gravity resistance (Hoson & Soga, 2003; Soga, 2010; Hosamani *et al*., 2022). In vascular plants, increased gravity generally suppresses longitudinal shoot growth while promoting radial expansion (Soga *et al*., 2018a,b; Shinohara *et al*., 2024). Hypergravity can also modify cell wall mechanical properties and composition, including cellulose content, xyloglucan metabolism, and the accumulation of lignin or other wall components (Wakabayashi *et al*., 2005; Tamaoki *et al*., 2006; Nakabayashi *et al*., 2006; Shinohara *et al*., 2024). Together, these responses contribute to the ability of plants to withstand gravitational loading.

On the other hand, our understanding of gravity resistance in small land plants such as bryophytes remains limited. Bryophytes, comprising three groups (hornworts, liverworts, mosses), represent the earliest extant clade of land plants and are believed to be monophyletic (Puttick *et al*., 2018). They are divergent from the first green plants to have successfully colonized terrestrial habitats *c.* 475 million years ago (Shaw & Renzaglia, 2004). Mosses, classified within the division Bryophyta, possess leafy shoots (gametophores) composed of leaf-like structures (phyllids) and stem-like axes (caulids) supported by multicellular rhizoids that anchor the gametophores to the substrate. Although bryophytes lack the lignified vascular tissues characteristic of vascular plants (Weng & Chapple, 2010; Lucas *et al*., 2013), certain mosses possess stereids (collectively known as the sterome). These thick-walled cells contribute to the mechanical support of the stem and leaf costa (Glime, 2017). Furthermore, the transcription factors that regulate stereid differentiation in the moss *Physcomitrium* (*Physcomitrella*) *patens* are homologous to those in *Arabidopsis thaliana*, which control xylem vessel differentiation and fiber (sclerenchyma) cell development (Xu *et al*., 2014). This suggests an evolutionary link between bryophytes and tracheophytes regarding the mechanical support and water-conducting systems in land plants. However, due to their diminutive size and weight, bryophytes may exhibit reduced plasticity in response to gravitational stimuli compared to vascular plants. Therefore, it is crucial to investigate whether mosses demonstrate gravity resistance in order to comprehend their responsiveness to changes in gravitational force and the evolutionary development of systems to cope with such changes in land plants.

To investigate how bryophytes respond biomechanically to altered gravity, we examined the morphological and mechanical properties of gametophores of the model moss *Physcomitrium patens* grown under microgravity aboard the International Space Station (ISS) and hypergravity in the laboratory. Previous studies have shown that hypergravity induces morphological and physiological changes in *P. patens*, including increased gametophore growth, rhizoid elongation, chloroplast enlargement, and enhanced photosynthetic activity (Takemura *et al*., 2017a,b; Kume *et al*., 2021; Hanba *et al*., 2025). However, whether these gravity-induced morphological changes are accompanied by changes in the mechanical properties of moss stems remains unknown. By examining stem morphology, bending stiffness, and effective elastic modulus under altered gravity, we aimed to determine whether moss gametophores exhibit biomechanical responses similar to those reported in vascular plants or employ a different strategy to cope with gravitational loading.

## Materials and methods

### Plant material and pre-cultivation

The gametophores of *Physcomitrium patens* Bruch & Schimp subsp. *patens* were excised at a distance of *c.* 3 mm from the apical shoot. The excised fragments were inoculated on a BCD agar medium (Nishiyama *et al*., 2000) supplemented with 1 mM CaCl_2_ in a growth chamber, and then pre-cultivated for 10 days at 25 °C under continuous white fluorescent light. The growth chamber initially designed for the Arabidopsis space experiment (Yano *et al*., 2013; Karahara *et al*., 2020) was re-designed for the microgravity experiments of *P. patens* gametophores. A volume of 60 ml of the agar medium was prepared within the chamber, wherein forty-eight gametophore fragments (6 × 8) were inoculated onto the agar medium with dimensions of H 2.5 cm × W 5.5 cm × D 4.5 cm (Fig. S1).

This type of cultivation chamber was used in all microgravity experiments. In the hypergravity experiments, it was used only to cultivate samples for measurements of total dry biomass and gametophore number.

### Microgravity experiments

Following pre-cultivation, the chambers were preserved at 4 °C and subsequently transported from Hokkaido University to Kennedy Space Center of the National Aeronautics and Space Administration (NASA). They were then launched to the ISS for cultivation lasting 25–26 days under conditions of microgravity (µ*g*) and artificial 1 *g* (S1*g*) in the Japanese Experiment Module ’Kibo’. Each chamber was placed in the Plant Experiment Unit (PEU) to provide and regulate plant growth conditions. Subsequently, the chambers were placed within the Cell Biology Experiment Facility (CBEF), which comprised a microgravity compartment and an artificial gravity compartment created through centrifugation (Yano *et al*., 2013). Ground control experiments (G1*g*) were conducted at the Japan Aerospace Exploration Agency (JAXA) in Tsukuba, Ibaraki, Japan, by cultivating the moss under the same conditions as those used in the ISS experiments. The culture conditions included a temperature range of 23–25 °C, a relative humidity range of 60–80 %, and a photosynthetic photon flux density at the surface of the culture medium utilizing red and blue LED irradiation at a ratio of 3:1, set at 30 µmol m^-2^ s^-1^. In the microgravity experiments, the chamber was ventilated by operating a pump for 20 s every 10 min to compensate for the lack of buoyancy-driven convection under microgravity. Furthermore, considering that the ambient CO_2_ concentration on board the ISS was measured at 3,900 ± 250 ppm, the CO_2_ concentration for the G1*g* experiment was adjusted to 3,500 ± 39 ppm to match the ISS concentration.

The microgravity experiments consisted of two runs conducted aboard the ISS. Run 1 was launched on 25 July 2019 aboard the SpaceX CRS-18 mission, and Run 2 on 5 December 2019 aboard the SpaceX CRS-19 mission. In each run, eight PEUs, each containing a single cultivation chamber, were used aboard the ISS. Four PEUs (serial numbers #001, #002, #101, and #102) were assigned to the µ*g* treatment, and the other four (serial numbers #003, #004, #103, and #104) to the S1*g* treatment. The ground control (G1*g*) was conducted using eight additional PEUs (serial numbers #06, #17, #82, #84, #27, #35, #02, and #47).

For three-point bending tests, two cultivation chambers were sampled from each gravity treatment in each run. To minimize potential effects of variation in cultivation conditions among PEUs, different pairs of PEUs were selected for sampling in the two runs. In Run 1, samples were collected from PEUs #001 and #101 (µ*g*), #003 and #103 (S1*g*), and #06 and #17 (G1*g*). In Run 2, samples were collected from PEUs #002 and #102 (µ*g*), #004 and #104 (S1*g*), and #27 and #35 (G1*g*). From each selected cultivation chamber, one-eighth of the moss canopy (3 cm²) was excised together with the underlying agar medium. The excised samples were placed upside down in 25-ml polypropylene tubes (AGC Techno Glass Co., Ltd., Shizuoka, Japan) filled with pure water to prevent mechanical damage and desiccation during transport. Samples from the ISS were returned to Earth at 4 °C and subsequently stored until analysis. Gametophore stems obtained from these samples were used for three-point bending tests, whereas morphological analyses were performed using gametophores from all PEUs in both runs.

The number of gametophores in each sample was determined, and gametophore stems were then subjected to three-point bending tests. Following the bending tests, the tested stems were combined with the remaining plant material that had not been subjected to bending tests. The combined plant material was then dried and weighed to determine total dry biomass. Both gametophore number and total dry biomass were expressed per 3 cm² of moss canopy.

### Hypergravity experiments

Following the pre-cultivation, the gametophores underwent a 26-day cultivation period at 10 *g* utilizing the MK-3 centrifugal plant cultivator (Matsukura Co., Kurobe, Japan) (Mori *et al*., 2017) at the University of Toyama. For the control treatment, the gametophores were cultured at 1 *g* under the same culture conditions as the 10 *g* experiments. The specified culture conditions included a temperature of 25 °C and a photosynthetic photon flux density at the surface of the medium provided by white LED illumination, set at 30 µmol m^-2^ s^-1^. Note that the CO_2_ concentration was *c.* 400 ppm (ambient air conditions), which corresponds to approximately one-tenth of that used in the microgravity experiments. During these experiments, each chamber received a weekly supply of 1 ml of sterile ultrapure water to prevent desiccation of the agar medium. Upon completion of cultivation, one-eighth of the moss canopy (3 cm²) was excised from the cultivation chambers under the 1 *g* and 10 *g* conditions. The samples were immersed in pure water and stored at 4 °C until further analysis. For the determination of total dry biomass and gametophore number, two independent cultivation experiments were conducted under 1 *g* and 10 *g* conditions. In each experiment, three cultivation chambers were used for each gravity treatment, yielding a total of six chambers per treatment across the two experiments.

For analyses of stem length, stem diameter, leaf number, rhizoid length, and stem mechanical properties, two to three independent cultivation experiments were conducted using gametophores cultivated in Petri dishes as described by Takemura *et al*. (2017a).

### Growth and morphological analyses

Gametophores were removed from the agar medium, placed on moist filter paper, and photographed using a digital camera (EOS M10, Canon, Tokyo, Japan) equipped with a 28-mm macro lens for rhizoid length measurements. After the leaves (phyllids) were removed, the stems (caulids) were placed on microscope slides and examined under a stereomicroscope (StereoZoom, Leica, Wetzlar, Germany). Stem and rhizoid dimensions were measured using ImageJ (Schneider et al., 2012). To determine dry biomass, gametophores collected from a 3 cm² canopy area were dried on a melamine sponge at 60 °C for 2 days and weighed using a precision balance (AL54, METTLER TOLEDO, Greifensee, Switzerland).

### Mechanical tests

The bending stiffness and effective elastic modulus of gametophore stems were estimated using three-point bending tests with a material testing machine (EZ-LX, Shimadzu Co., Kyoto, Japan) (Niklas & Spatz, 2012; Shah *et al*., 2017). Specifically, leaves and rhizoids were removed before testing, and each stem was placed on two supports separated by a span of 2–3 mm. A load was applied to the midpoint at a displacement rate of 10 mm min^-1^ (Video S1), and force and displacement were recorded at 0.01-s intervals. The ratio of span to depth, where span is the distance between supports and depth is the stem diameter, was 12.0 ± 0.1. According to classical beam theory, the midspan deflection (*y*) of a simply supported beam subjected to a central point load is given by:

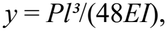

where *P* is the applied force, *l* is the support span, *E* is the elastic modulus, and *I* is the second moment of area. Based on this relationship, the apparent bending stiffness before correction for shear deformation (*D₀*) was calculated as:

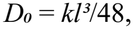

where *k* is the slope of the linear region of the force–displacement curve. Assuming a circular stem cross-section, the second moment of area (*I*) was calculated as

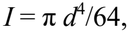

where *d* is the stem diameter. The apparent elastic modulus before shear correction (*E_0_*) was then calculated as

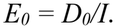

Because shear deformation contributes to the measured displacement, a specimen-specific correction factor (*C*) was applied:

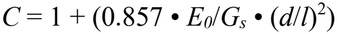

where *G_s_* is the shear modulus. For the shear correction, the ratio of elastic modulus to shear modulus (*E_0_*/*G_s_*) was assumed to be 16 for all specimens because it varies between 8 and 24 in most cases (Divos *et al*., 1998).

The shear-corrected elastic modulus (*E’*) and bending stiffness (*D_c_*) were calculated as

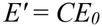

and

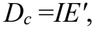

respectively. Unless otherwise stated, the bending stiffness and elastic modulus reported below refer to these shear-corrected values. The elastic modulus represents an effective property of the whole stem rather than the intrinsic modulus of the cell-wall material.

### Microscopic analysis

Following cultivation, the gametophores were fixed in 0.1 M sodium phosphate buffer (pH 7.4) containing 2% (w/v) paraformaldehyde and 0.5% (v/v) glutaraldehyde and subsequently embedded in LR White resin (Electron Microscopy Sciences, Hatfield, PA, USA). In the microgravity experiment, fixation of the flight samples was performed aboard the ISS, and resin embedding was carried out on the ground after the samples were returned to Earth. Sections (0.8 µm thick) were stained with 0.05% (w/v) Toluidine Blue O at 80 °C for 1 min and then rinsed with ultrapure water. Cell size and density were determined using a light microscope (Eclipse Ei, Nikon Co., Tokyo, Japan), and cell wall thickness was determined using a tabletop scanning electron microscope (TM4000Plus II, Hitachi, Ltd., Tokyo, Japan). All measurements were performed using ImageJ.

Cell wall thickness was measured in transverse sections obtained from the middle region of gametophore stems. SEM images were acquired using backscattered electrons at an accelerating voltage of 10 kV and a magnification of ×1,200. For each gravity treatment, one to three SEM images were obtained from each of six gametophores, yielding 10–13 images per treatment. Cell wall thickness was measured at a total of 204–220 locations per treatment. Cell wall thickness was measured in two cell layers of the gametophore stem: the epidermis and the immediately underlying cortical cell layer. For measurements at interfaces between adjacent cells, the combined thickness of the two adjoining cell walls, including the middle lamella, was measured. The combined thickness was used for subsequent analyses without dividing it by two.

Transverse cell density was determined from six transverse stem sections per gravity treatment by dividing the total number of cells in each section by its cross-sectional area. Epidermal and cortical cell lengths were measured along the longitudinal axis of the stem using longitudinal sections obtained from the middle region of gametophore stems. For each gravity treatment, 6–11 longitudinal sections were examined. Depending on cell type and gravity treatment, 113–127 cells were measured in the microgravity experiment and 77–87 cells in the hypergravity experiment.

The same procedures were used for microscopic analyses in both the microgravity and hypergravity experiments.

### Statistical analysis

Statistical analyses were performed using Python (version 3.13.5) with SciPy (version 1.17.0) and NumPy (version 2.3.5). Differences among gravity treatments in the microgravity experiment were evaluated using the Tukey–Kramer test, whereas differences between the two gravity treatments in the hypergravity experiment were evaluated using Welch’s *t*-test. The relationships between stem cross-sectional area and transverse cell density and between stem cross-sectional area and cell number were examined using ordinary least-squares linear regression. Statistical significance was defined as *P* < 0.05. Sample sizes (*n*) are specified in the figures or figure legends. ChatGPT (OpenAI, GPT-6.2 Sol) was used to assist in developing Python scripts for the statistical analyses. The authors reviewed the scripts, verified the analytical procedures and results, and take full responsibility for the analyses reported.

## Results

### Altered gravity affects the growth and morphology of *P. patens* gametophores

Fig. 1a shows the appearance of *P. patens* canopies after cultivation under microgravity and hypergravity conditions. The *P. patens* gametophores grew well under all gravity conditions and showed no visible abnormalities, such as chlorosis or abnormal growth. The growth direction of gametophores under microgravity (µ*g*) was similar to that under artificial 1 *g* aboard the ISS (S1*g*), consistent with a phototropic response to illumination from above (Video S2). Note that the rhizoid growth direction has been analyzed by Yamaura *et al*. (2022).

**Fig. 1.**
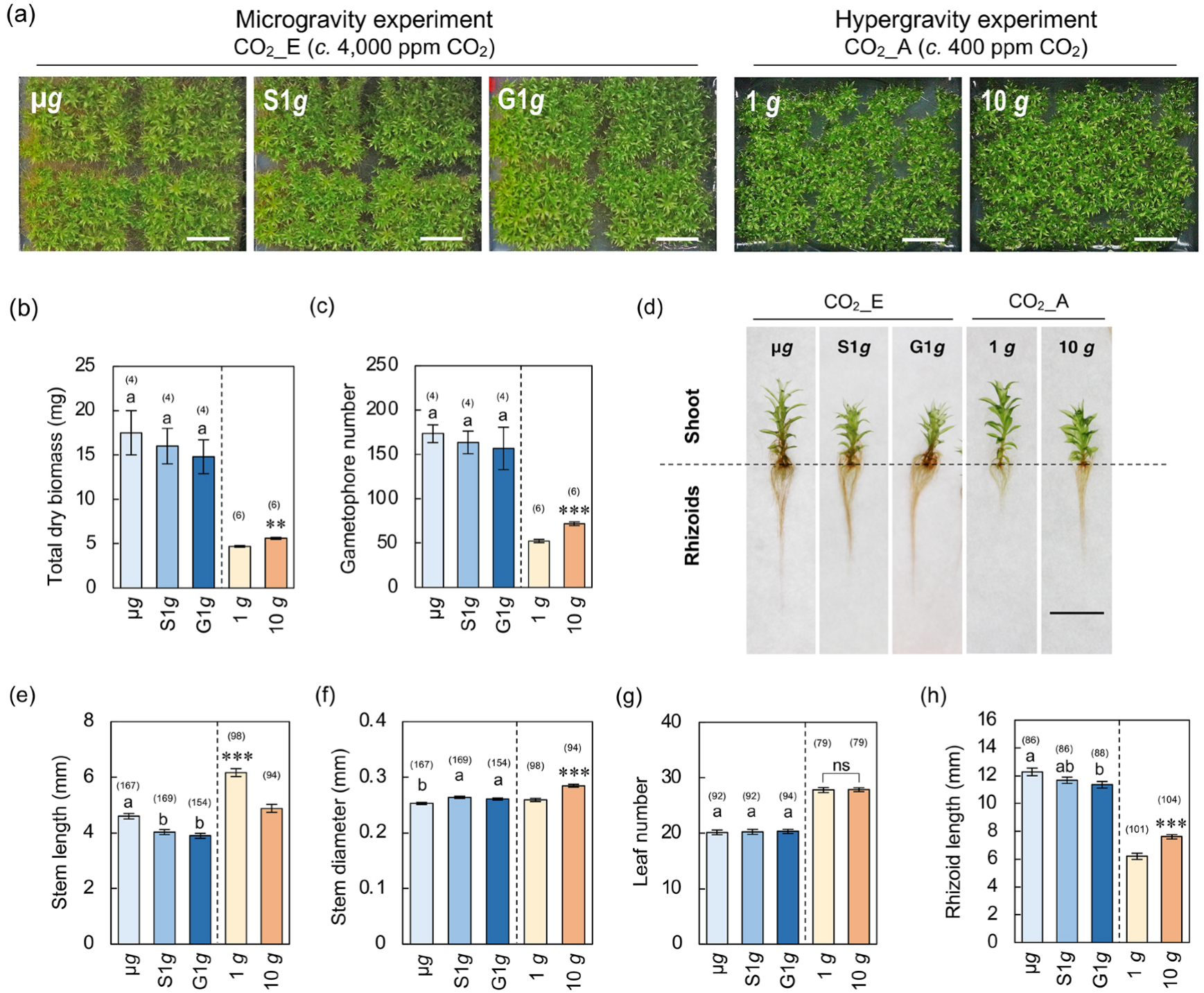
Effects of microgravity and hypergravity on the growth and morphology of *Physcomitrium patens* gametophores. The microgravity experiment was conducted under elevated CO₂ (CO₂_E, *c.* 4,000 ppm), and the hypergravity experiment under ambient CO₂ (CO₂_A, *c.* 400 ppm). (a) Top views of gametophore canopies under each gravity treatment. Bars, 1 cm. (b, c) Total dry biomass (b) and gametophore number (c) measured in samples collected from 3 cm² of canopy. (d) Representative gametophores showing the shoot and rhizoids under each gravity treatment. Bar, 5 mm. (e–h) Stem length (e), stem diameter (f), leaf number (g), and rhizoid length (h). The error bars denote 1SE, and sample sizes are given in parentheses. For each variable in the microgravity experiment, means that do not share a letter differ significantly (Tukey–Kramer test, *P* < 0.05). In the hypergravity experiment, asterisks indicate significant differences between the 1 *g* and 10 *g* treatments (Welch’s *t*-test, ** *P* < 0.01, *** *P* < 0.001). ns indicates a nonsignificant difference. µ*g*, microgravity. S1*g*, onboard 1 *g* control on the International Space Station. G1*g*, ground-based 1 *g* control.

Growth analysis showed no significant differences in total dry biomass among µ*g*, S1*g*, and 1 *g* on the ground (G1*g*) in the microgravity experiments, while in the hypergravity experiments, total dry biomass at 10 *g* was significantly higher than that at 1 *g* (Fig. 1b). Gametophore number (Fig. 1c) showed a similar pattern to total dry biomass, suggesting that differences in biomass accumulation were at least partly associated with differences in gametophore production during cultivation.

The morphogenesis of the gametophores was affected by altered gravity conditions (Fig. 1d). In both microgravity and hypergravity experiments, the stems became shorter and thicker under higher gravity conditions (Figs. 1e, f). On the other hand, the leaf numbers were nearly constant regardless of gravity conditions (Fig. 1g). The length of rhizoids showed opposite responses between the microgravity and hypergravity experiments (Fig. 1h): in the microgravity experiments, the length tended to decrease with increasing gravity, while in the hypergravity experiments, it significantly increased. The growth and morphological properties obtained from the hypergravity experiments were almost the same as those previously reported by Takemura *et al*. (2017a). These gravity-dependent changes in stem morphology prompted us to examine whether the mechanical properties of the stems were also altered.

### Mechanical properties of *P. patens* gametophores under altered gravity conditions

Fig. 2 shows the effects of hypergravity on the mechanical properties of *P. patens* gametophore stems. The second moment of area (*I*) was significantly greater at 10 *g* than at 1 *g* (Fig. 2a), consistent with the increase in stem diameter under hypergravity. In contrast, the estimated effective elastic modulus (*E’*) was significantly lower at 10 *g* than at 1 *g* (Fig. 2b). Despite these contrasting changes, shear-corrected bending stiffness (*Dc*) did not differ significantly between the two gravity treatments (Fig. 2c).

**Fig. 2.**
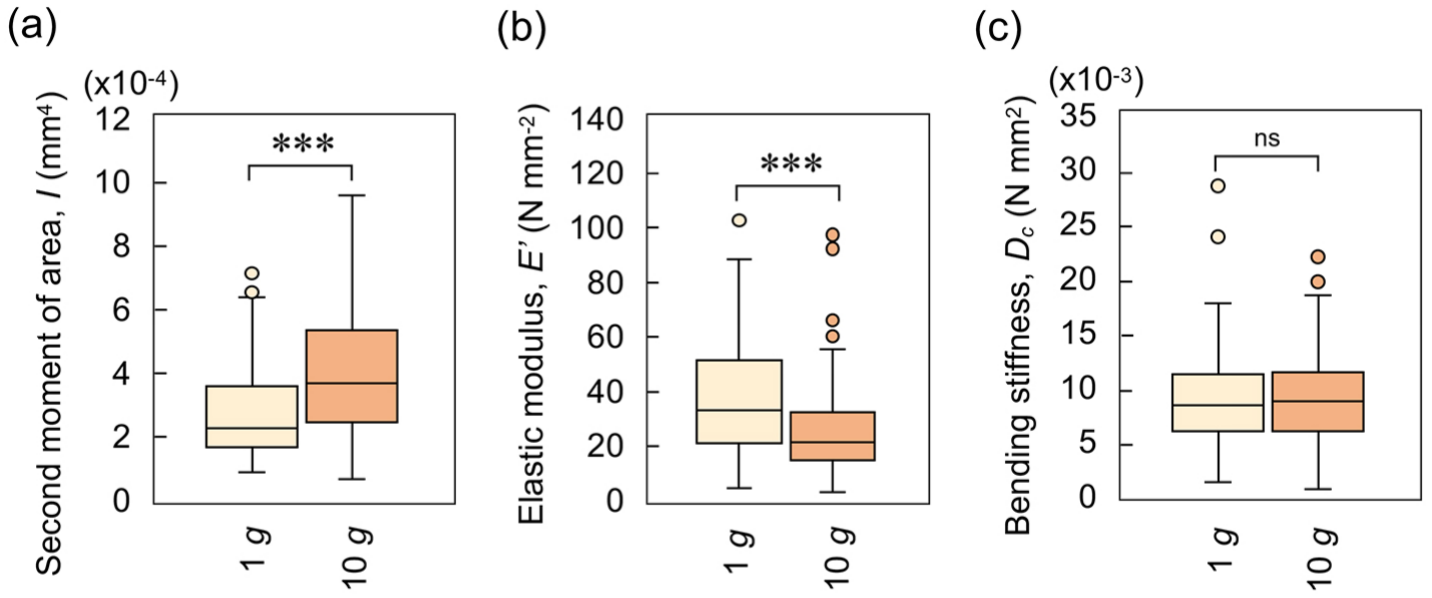
Effects of hypergravity on the mechanical properties of gametophore stems of *Physcomitrium patens*. (a) Second moment of area (*I*), calculated from the stem diameter measured after leaf removal, assuming a circular cross-section. (b, c) Estimated effective elastic modulus (*E′*) (b) and bending stiffness (*D_c_*) (c), derived from three-point bending tests with correction for shear deformation (see Materials and Methods). Box plots summarize measurements from 97 stems grown at 1 *g* and 103 stems grown at 10 *g*. Horizontal lines within the boxes indicate medians, and individual circles indicate outliers. For each variable, the 1 *g* and 10 *g* treatments were compared using Welch’s *t*-test. Three asterisks indicate *P* < 0.001, and ‘ns’ indicates a nonsignificant difference.

Fig. 3 shows the mechanical properties of gametophore stems grown under µ*g*, S1*g*, and ground G1*g* conditions. The second moment of area was lower under µ*g* than under the 1 *g* control conditions (Fig. 3a), consistent with the smaller stem diameter under microgravity. In contrast, the estimated effective elastic modulus was higher under µ*g* than under the 1 *g* control conditions (Fig. 3b). However, no significant differences in bending stiffness were detected among the three gravity treatments (Fig. 3c).

**Fig. 3.**
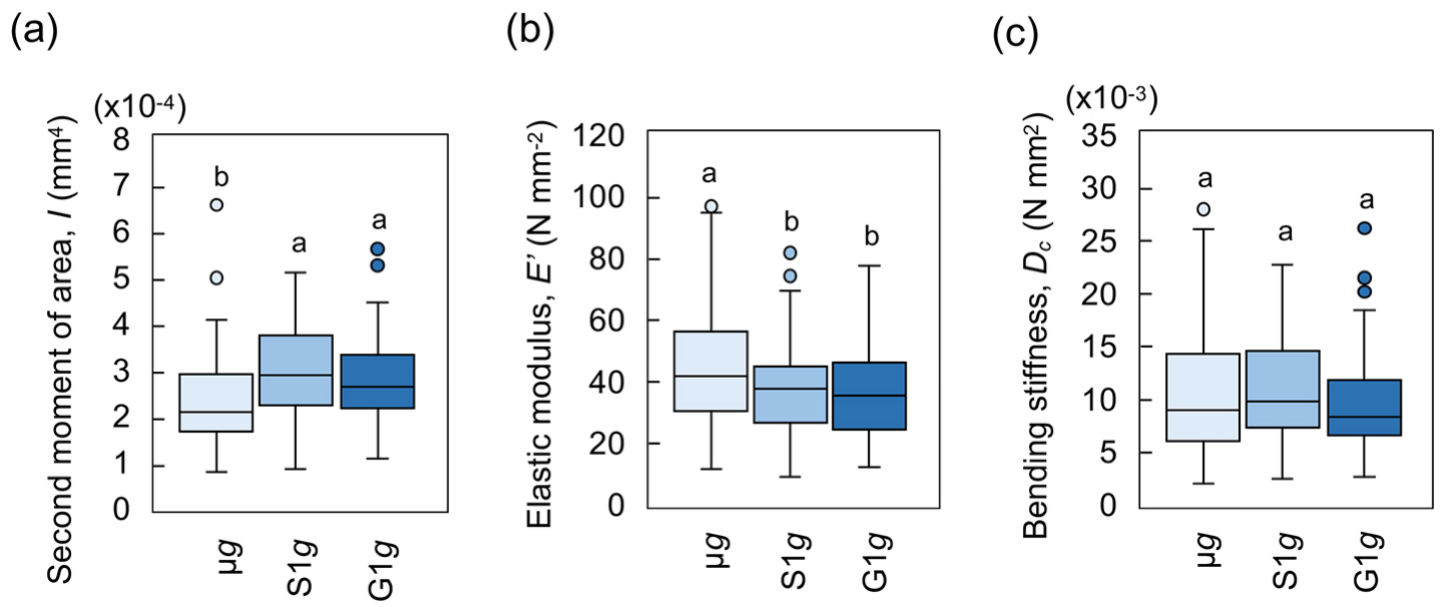
Effects of microgravity on the mechanical properties of the *Physcomitrium patens* gametophore stems. After leaves were removed, stem diameter was measured, and the second moment of area (*I*) was calculated assuming a circular cross-section (a). Estimated effective elastic modulus (*E’*) (b) and bending stiffness (*D_c_*) (c) were estimated from three-point bending tests and corrected for shear deformation (see the Materials and Methods). Data are presented as box plots with outliers shown (*n* = 77 stems at µ*g*, 75 stems at S1*g*, and 62 stems at G1*g*). Different letters indicate significant differences among treatments according to the Tukey–Kramer test (*P* < 0.05). µ*g*, microgravity. S1*g*, onboard 1 *g* control on the International Space Station. G1*g*, ground-based 1 *g* control.

Thus, in both experiments, gravity-dependent changes in the second moment of area were accompanied by changes in the estimated effective elastic modulus in the opposite direction, while no significant differences in overall bending stiffness were detected among gravity treatments.

### Stem cell wall thickness and cell density under altered gravity

To investigate the possible causes of the changes in the estimated effective elastic modulus of the gametophore stems grown under the microgravity and hypergravity conditions, we measured the cell wall thickness of the stem using scanning electron microscope (SEM) images (Fig. 4a), because cell wall thickness could be one of the parameters that affect cell stiffness (Bolduc *et al*., 2006). Cell wall thickness was measured in the epidermis of the gametophore stem and in the immediately underlying cortical cell layer. Measurements from the two layers were pooled for statistical analysis. In the microgravity experiment, cell wall thickness was significantly greater in S1*g* than in G1*g*, while µ*g* did not differ significantly from either control (Fig. 4b). In the hypergravity experiment, cell wall thickness did not differ significantly between the 1 *g* and 10 *g* treatments (Fig. 4b).

**Fig. 4.**
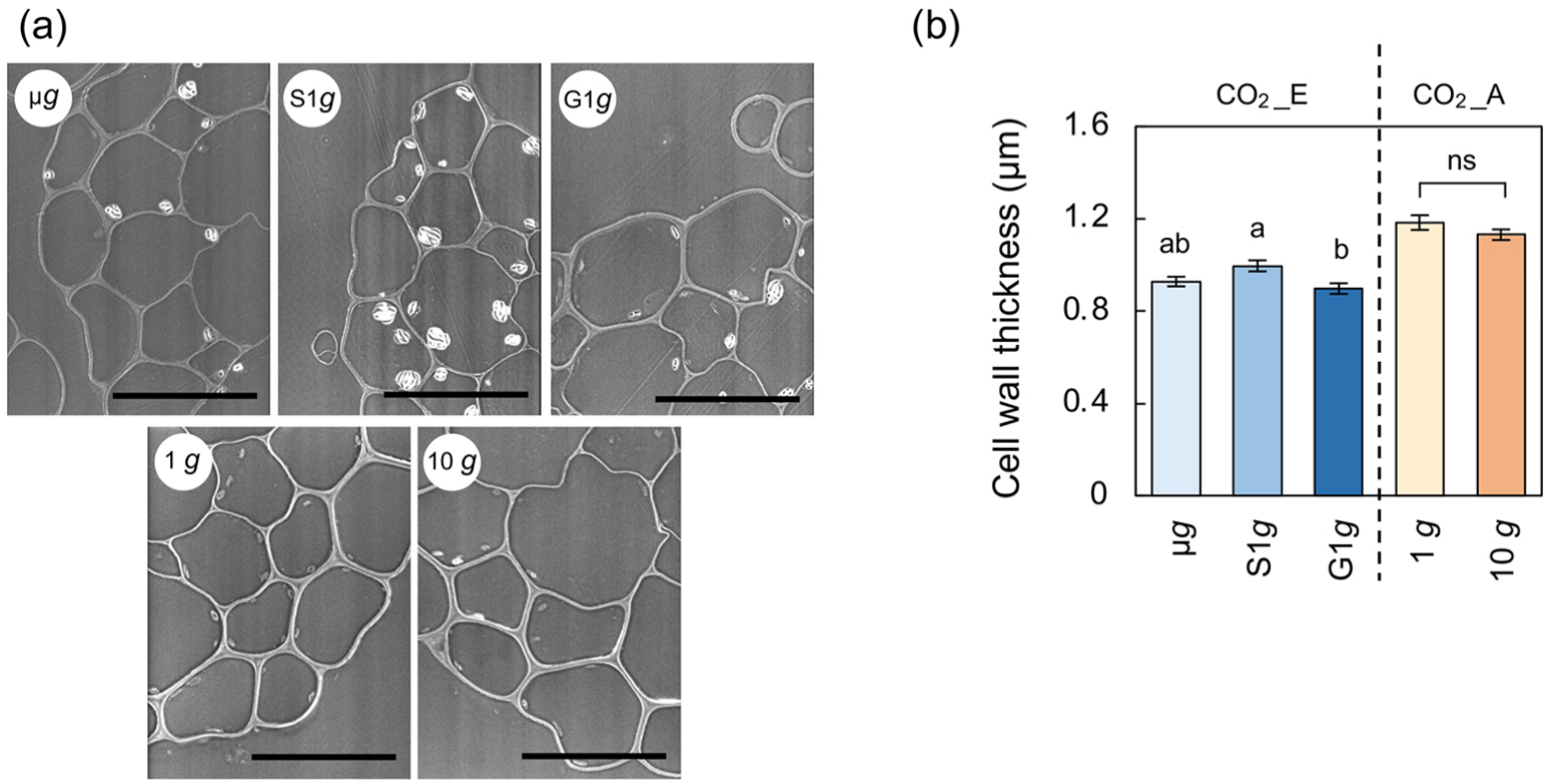
Cell wall thickness in gametophore stems of *Physcomitrium patens* in the microgravity and hypergravity experiments. (a) Representative scanning electron micrographs of transverse sections taken from the middle region of gametophore stems. Backscattered electron images were acquired at ×1,200 magnification and an accelerating voltage of 10 kV. Bars, 20 µm. (b) Cell wall thickness measured in the epidermis and the immediately underlying cortical cell layer. Measurements from the two layers were pooled for analysis, with 204–220 measurements from 10–13 micrographs per gravity treatment. Bars show means, and error bars indicate ± 1SE. In the microgravity experiment, means that do not share a letter differ significantly (Tukey–Kramer test, P < 0.05). In the hypergravity experiment, ‘ns’ indicates a nonsignificant difference between the 1 *g* and 10 *g* treatments (Welch’s *t*-test). µ*g*, microgravity. S1*g*, onboard 1 *g* control on the International Space Station. G*1*g, ground-based 1 *g* control. CO₂_E, elevated CO₂ (*c.* 4,000 ppm). CO₂_A, ambient CO₂ (*c.* 400 ppm).

We quantified transverse cell density (the number of cells per unit cross-sectional area) in transverse sections taken from the middle region of gametophore stems (Fig. 5a). In the microgravity experiment, median transverse cell density was higher in the µ*g* treatment than in either 1 *g* control (S1*g* and G1*g*), but no significant differences were detected among the three treatments (Fig. 5b). In the hypergravity experiment, transverse cell density was significantly lower at 10 *g* than at 1 *g* (Fig. 5b). We fitted separate linear regressions for the microgravity and hypergravity experiments to examine how transverse cell density and cell number varied with stem cross-sectional area. In both experiments, the fitted slope was negative for transverse cell density (Fig. 5c1,c2) and positive for the number of cells per cross-section (Fig. 5c3,c4). Thus, larger stem cross-sections generally contained more cells but had fewer cells per unit area.

**Fig. 5.**
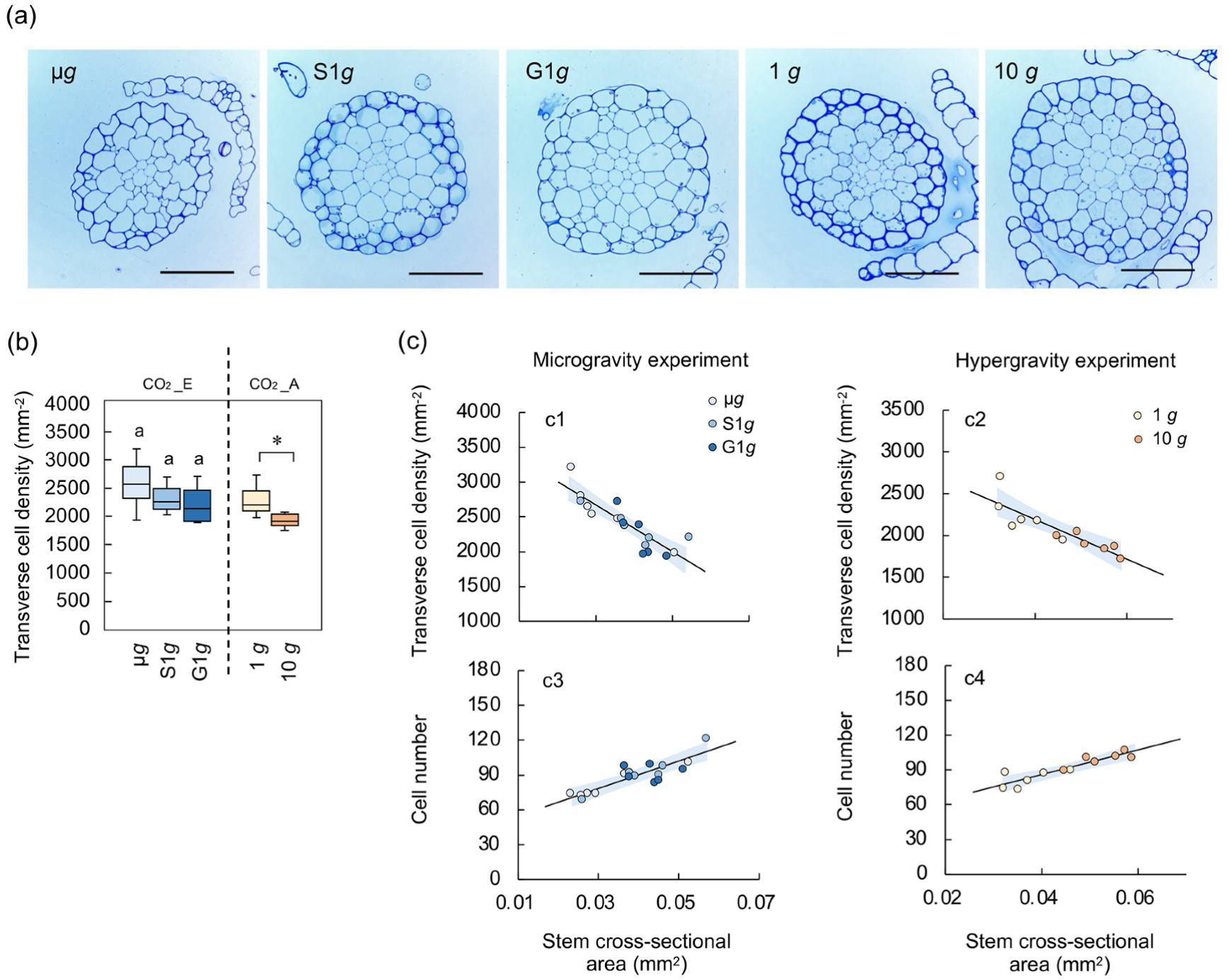
Transverse cell density and cell number in gametophore stems of *Physcomitrium patens* in the microgravity and hypergravity experiments. (a) Representative micrographs of transverse sections taken from the middle region of gametophore stems. Bars, 100 µm. (b) Box plots of transverse cell density based on six cross-sections per gravity treatment. For the microgravity experiment, treatments sharing a letter did not differ significantly (Tukey–Kramer test, *P* ≥ 0.05). For the hypergravity experiment, the asterisk indicates a significant difference between the 1 *g* and 10 *g* treatments (Welch’s t-test, *P* < 0.05). (c) Relationships of stem cross-sectional area with transverse cell density (c1, c2) and cell number per cross-section (c3, c4) in the microgravity (c1, c3) and hypergravity (c2, c4) experiments. Solid lines show linear regressions fitted separately for each experiment, with all gravity treatments within that experiment included in each fit. Shaded bands indicate 95% confidence intervals for the fitted mean responses. µ*g*, microgravity. S1*g*, onboard 1 *g* control aboard the International Space Station. G1*g*, ground-based 1 *g* control. CO₂_E, elevated CO₂ (*c.* 4,000 ppm). CO₂_A, ambient CO₂ (*c.* 400 ppm).

To assess longitudinal cellular organization, we measured epidermal and cortical cell lengths in longitudinal sections of the central region of gametophore stems (Table 1). Neither epidermal nor cortical cell length differed significantly between µ*g* and S1*g* in the microgravity experiment or between 1 *g* and 10 *g* in the hypergravity experiment. However, epidermal cells were significantly longer at G1*g* than at S1*g*, whereas cortical cells were significantly longer at G1*g* than at µ*g*. These results suggest that gravity-associated changes in cellular organization were more pronounced in the transverse direction than in the longitudinal direction.

**Table 1.** Longitudinal cell lengths (µm) in gametophore stems of *Physcomitrium patens*.

| Cell type | Microgravity experiment |  |  | Hypergravity experiment |  |  |
|  | µ*g* | S1*g* | G1*g* | 1 *g* | 10 *g* | Welch’s *t*-test |
|---|---|---|---|---|---|---|
| Epidermal | 74.2 ± 2.3<sup>ab</sup> | 69.9 ± 2.3<sup>b</sup> | 80.7 ± 2.9<sup>a</sup> | 100.3 ± 4.6 | 107.6 ± 4.9 | ns |
| Cortical | 100.3 ± 3.7<sup>b</sup> | 108.9 ± 3.8<sup>ab</sup> | 121.2 ± 4.8<sup>a</sup> | 138.9 ± 5.9 | 143.8 ± 5.6 | ns |

Epidermal and cortical cell lengths were measured in 6–11 longitudinal stem sections per gravity treatment. Values are means ± 1SE. Depending on the cell type and treatment, 113–127 cells were measured in the microgravity experiment and 77–87 cells in the hypergravity experiment. Within each cell type in the microgravity experiment, means that do not share a superscript letter differ significantly (Tukey–Kramer test, *P* < 0.05). In the hypergravity experiment, ns indicates that the difference between the 1 g and 10 g treatments was not significant (Welch’s t-test). µ*g*, microgravity. S1*g*, onboard 1 *g* control on the International Space Station. G1*g*, ground-based 1 *g* control.

## Discussion

### *P. patens* exhibits a distinct biomechanical response to altered gravity compared with vascular plants

Mosses exhibit gravity-dependent regulation of growth orientation and morphology, including gravitropic growth of protonemata and gametophores (Knight & Cove, 1991; Wang *et al*., 2026). In *P. patens*, hypergravity has been shown to suppress gametophore elongation and increase gametophore production (Takemura *et al*., 2017a; Hanba *et al*., 2025). However, how gravity affects the mechanical properties of moss gametophore stems remains poorly understood. In the present study, we investigated the morphological and biomechanical responses of *P. patens* gametophores to altered gravity. In vascular plants, increased gravitational loading generally promotes mechanical reinforcement of supporting organs, as demonstrated by tensile tests and breaking load measurements (Hoson *et al*., 2002; Soga *et al*., 2014). In contrast, although the stems of *P. patens* became thicker with increasing gravity, no significant differences in bending stiffness were detected among gravity treatments in either experiment. This response contrasts with the mechanical reinforcement commonly reported in vascular plants.

Although the estimated effective elastic modulus (*E′*) of gametophore stems differed among gravity treatments, we detected no significant differences in stem cell wall thickness between either altered-gravity treatment and its corresponding controls. Changes in other aspects of wall structure or in wall composition could nevertheless contribute to the observed differences in *E′*. For example, in *P. patens*, leaf midrib stereids of the *ppcesa3/8* double knockout developed thickened secondary walls despite a marked reduction in cellulose deposition (Norris et al., 2017), illustrating that wall thickness alone provides limited information about wall composition. In vascular plants, changes in the abundance or molecular properties of wall components such as cellulose, hemicelluloses, and phenolic compounds have been proposed as mechanisms by which altered gravity may influence wall mechanics (Hoson & Wakabayashi, 2015; Wakabayashi *et al*., 2015). Pectin methylesterification can also influence wall stiffness (Hongo *et al*., 2012). Whether changes in wall composition, organization, or stiffness contributed to the observed differences in stem *E′* remains unresolved because these wall properties were not measured directly.

The organization of stem tissues may also influence the estimated effective elastic modulus (*E′*) of gametophore stems (Gibson, 2012). Transverse cell density was significantly lower at 10 *g* than at 1 *g*, whereas no significant difference in cell density was detected among treatments in the microgravity experiment (Fig. 5b). When the two experiments were analyzed separately, transverse cell density was negatively associated with stem cross-sectional area in both experiments (Fig. 5c1,c2), while the number of cells per cross-section was positively associated with area (Fig. 5c3,c4). Thus, larger stem cross-sections generally contained more cells, but fewer cells per unit area. These findings suggest that changes in cellular organization associated with stem diameter may contribute to variations in effective elastic modulus. Variation in the number of cells per unit stem cross-sectional area may also have contributed to differences in *E′* among gravity treatments. If differences in cell packing altered the fraction or radial distribution of cell wall material, they could have affected the effective modulus of the stem (Niklas, 1989; Biehle *et al*., 1998).

Hanba *et al*. (2025) reported that gametophore stems tended to be shorter under hypergravity in *P. patens*. At 6 and 10 *g*, canopy photosynthesis increased in association with larger chloroplasts and a greater number of gametophores. Overexpression of the AP2/ERF transcription factor ISSUNBOSHI1 (IBSH1) at 1 *g* reproduced several of these responses, including shorter gametophore shoots. This raises the question of whether IBSH1 also contributes to changes in stem geometry and tissue mechanical properties under hypergravity. Comparing wild-type plants and lines expressing a dominant repressor of IBSH1 at both 1 and 10 *g*, with independent measurements of tissue mechanical properties, could help test whether IBSH1 contributes to biomechanical homeostasis through compensatory changes that buffer stem bending stiffness.

### Canopy-level growth responses of *P. patens* to altered gravity

In both the present study and previous hypergravity experiments (Takemura *et al*., 2017a,b; Hanba *et al*., 2025), total dry biomass and gametophore number were significantly higher at 10 *g* than at 1 *g*, indicating enhanced canopy-level growth under hypergravity. In contrast, neither variable differed significantly among µ*g*, S1*g*, and G1*g* in the microgravity experiments. However, these contrasting responses should be interpreted in the context of the different CO₂ conditions used in the two sets of experiments. The CO₂ concentration during the ISS experiments was *c.* 10 times that during the hypergravity experiments, and total dry biomass was approximately three times as high (Fig. 1b). Elevated CO₂ may have promoted photosynthesis and biomass accumulation, as previously reported in *P. patens* (Mohanasundaram *et al*., 2024). Given the relatively low irradiance used in the present study (30 µmol m⁻² s⁻¹), elevated CO₂ may have alleviated CO₂ limitation of photosynthesis, making light availability a more prominent limiting factor under the ISS conditions (Farquhar *et al*., 1980). Such differences in photosynthetic limitations may have influenced the growth responses to gravity, although this possibility was not directly assessed in the present study.

Elevated CO₂ can influence photosynthesis and carbon partitioning through sugar signaling and hormonal interactions (Thompson *et al*., 2017). In *P. patens*, elevated CO₂ has been associated with changes in the expression of genes involved in starch synthesis (Shinde *et al*., 2015). Rhizoids appeared more abundant in the microgravity experiments than in the hypergravity experiments, raising the possibility that elevated CO₂ influenced carbohydrate allocation to rhizoid development. Because gametophores can develop from rhizoid cells as well as caulonemal cells (Kofuji & Hasebe, 2014; Kume e*t al*., 2021), increased rhizoid development might also have contributed to gametophore production. Consistent with this possibility, elevated CO₂ has been reported to promote rhizoid elongation, caulonemal differentiation, gametophore production, and dry biomass accumulation in *P. patens* (Mohanasundaram *et al*., 2024).

### Morphological responses of *P. patens* gametophores to altered gravity

Unlike canopy-level growth, stem morphology showed consistent responses to altered gravity: gametophore stems became shorter and thicker with increasing gravity. Similar changes in growth anisotropy have been reported in vascular plants (Hoson & Soga, 2003; Soga, 2013; Hosamani *et al*., 2022; Shinohara *et al*., 2024), suggesting that gravity-dependent regulation of shoot morphology may be a common feature of land plants. In vascular plants, growth anisotropy is associated with the orientation of cellulose microfibrils, which is influenced by cortical microtubules (Bringmann *et al*., 2012). Indeed, altered gravity has been shown to affect cortical microtubule orientation in Arabidopsis seedlings (Soga *et al*., 2018a,b; Kato *et al*., 2022). Whether similar mechanisms regulate stem growth in *P. patens* remains unknown.

Our anatomical observations provide some insight into the cellular basis of these morphological responses. Leaf number per gametophore remained relatively constant across gravity treatments, suggesting that leaf production was less sensitive to altered gravity than stem elongation and radial growth. Leaf development in *P. patens* involves asymmetric divisions of the shoot apical cell and subsequent divisions that contribute to leaf and stem formation (Harrison *et al*., 2009; Kofuji & Hasebe, 2014). The relatively stable leaf number may therefore indicate that gravity-dependent changes in stem morphology occur without major changes in leaf initiation. Similar stability in leaf number under altered gravity has been reported in Arabidopsis (Brown *et al*., 1976; Karahara *et al*., 2020).

At the cellular level, larger stem cross-sections contained more cells but exhibited lower transverse cell density, whereas longitudinal cell lengths showed relatively limited responses to altered gravity. These observations suggest that changes in transverse cellular organization are associated with gravity-dependent variation in stem diameter. However, the relative contributions of cell division and cell expansion to these morphological changes remain to be determined.

### Concluding remarks

In summary, we found that gametophore stems of *P. patens* exhibited gravity-dependent changes in stem geometry and estimated effective elastic modulus, whereas no significant differences in bending stiffness were detected among gravity treatments in either the microgravity or hypergravity experiment. The second moment of area increased with increasing gravity, whereas the estimated effective elastic modulus decreased. These opposing changes are consistent with the absence of statistically detectable differences in bending stiffness despite gravity-dependent changes in stem morphology.

Mosses are generally much smaller and lighter than vascular plants and may therefore require less mechanical reinforcement to support their own weight. The biomechanical response observed in *P. patens* raises the possibility that moss gametophores exhibit a form of biomechanical homeostasis distinct from the gravity resistance responses commonly reported in vascular plants. Although the mechanisms underlying this apparent homeostasis remain to be elucidated, our findings provide a new perspective on the diversity of biomechanical strategies by which land plants cope with gravitational loading.

## Supporting information

Dataset S1. Microgravity experiment data

Dataset S2. Hypergravity experiment data

Fig. S1. Cultivation chamber

Video S1. Three-point bending test

Video S2. Time-lapse of gametophore growth aboard the ISS

## Acknowledgements

We thank Mr. Akihisa Mori, Mr. Tomoya Sasaki and Mr. Kazuki Asano (University of Toyama) for their technical assistance with the bending tests, and Dr. Marcel Pascal Beier (Fukushima Institute for Research, Education and Innovation, F-REI) for his valuable comments on the manuscript. We also thank Mr. Haruo Kasahara (Japan Manned Space Systems), Dr. Sachiko Yano and Dr. Chiaki Yamazaki (Japan Aerospace Exploration Agency, JAXA) for their support and management of the space experiments, and the ISS crew members for their contributions to the microgravity experiments aboard the ISS.

This work was partly supported by the Environmental response and utilization of mosses in space – "SpaceMoss" project – funded by the "Kibo" utilization feasibility study of Japan Aerospace Exploration Agency (JAXA), Front loading research grant funded by JAXA and Institute of Space and Astronautical Science (ISAS) Expert Committee for Space Environment Utilization Science, MEXT/JSPS KAKENHI Grant Numbers JP21K19272 and JP23K17399, and Miyagi University designated research fund (special promotion research).

## Author contributions

HK, AK and TF conceived and designed the study. HK, YO, IK, YTH, YH, AK, TF, TSh, TSu and MK planned and conducted the spaceflight experiments. HK and RS performed the hypergravity experiments. HK, RS and YO conducted the morphological measurements and three-point bending tests. HK, YO, IK, YTH, YH, DT, AK and TF analyzed and interpreted the data and contributed to manuscript preparation. HK wrote the first draft of the manuscript. All authors contributed to the revision of the manuscript and approved the final version.

## Data availability

The data supporting the findings of this study, including measurements of gametophore growth, stem morphology and mechanical properties under altered gravity, are provided in the Supplementary Materials (Datasets S1 and S2).

## Supplementary Materials

**Dataset S1** Data on gametophore growth, stem morphology and mechanical properties of *Physcomitrium patens* under microgravity.

**Dataset S2** Data on gametophore growth, stem morphology and mechanical properties of *Physcomitrium patens* under hypergravity.

**Fig. S1** Cultivation chamber developed for growing *Physcomitrium patens* gametophores in microgravity experiments.

**Video S1** Three-point bending test of a *Physcomitrium patens* gametophore stem.

**Video S2** Time-lapse video of *Physcomitrium patens* gametophores growing aboard the International Space Station under microgravity and artificial 1 *g* conditions.

