## Supplementary material for "Evidence for biomechanical homeostasis in gametophores of the moss *Physcomitrium patens* under altered gravity": Fig. S1. Cultivation chamber

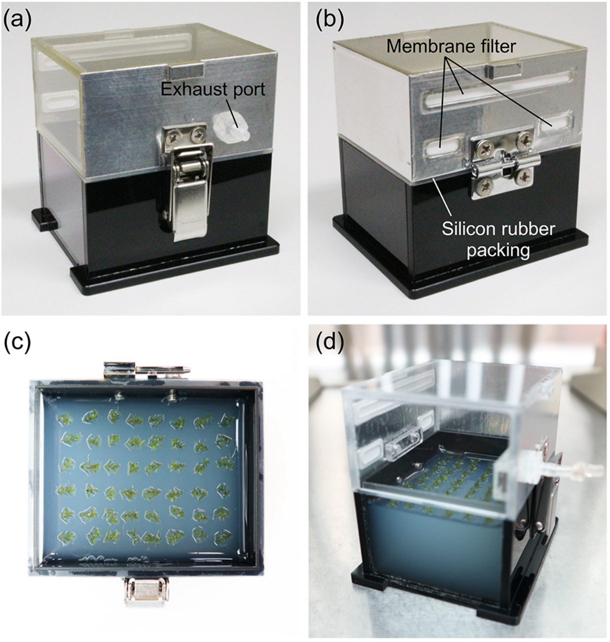


**Fig. S1** Cultivation chamber developed for growing *Physcomitrium patens* gametophores in microgravity experiments. (a) Front and (b) rear views of the chamber (internal dimensions: 6 cm high × 5.5 cm wide × 4.5 cm deep). The chamber consisted of an upper cover equipped with an exhaust port and membrane filters to allow ventilation, and a lower container holding the agar medium. The top and left sides of the chamber were transparent. (c) Top and (d) side views of the chamber immediately before pre-cultivation. The agar medium was inoculated with 48 gametophore fragments.
